# Susceptibility of human valence judgment to model-guided, near-indiscriminable visual perturbation

**DOI:** 10.64898/2026.12.04.771462

**Authors:** Gwangsu Kim, James J. DiCarlo

## Abstract

Contemporary artificial neural networks (ANNs) increasingly model human visual processing and its resulting perceptual states, but their potential to guide non-invasive, non-detectable modulation of other mental states remains largely unexplored. Here, we show that human valence judgment is susceptible to targeted, nearly indiscriminable image perturbations identified by such ANNs. Using ANN models extended to predict image-evoked human valence judgments, we identified low-norm pixel perturbations that maximized model-predicted judgment shifts. Large-scale online psychophysics revealed that these perturbations did cause targeted shifts in population-average valence judgments. Notably, significant shifts persisted even when perturbations were nearly indiscriminable, including cases in which forced-choice matching accuracy did not differ significantly from chance. These findings highlight the technological potential of today’s image-computable models for modulating affective judgments, while raising concerns about their covert adversarial use.

---

The human visual system rapidly produces internal mental states from visual scenes striking the eyes. These mental states correspond not only to what the subject believes is present in the world, but also to his or her beliefs about its affective significance (*1, 2*).

The neural mechanisms that underlie these visually-driven computations and the corresponding mental states are increasingly explained and predicted by contemporary artificial neural network (ANN) models of visual processing, many of which achieve human-level performance on visual tasks (*3, 4*). Some of these ANN models have become the leading accounts of the mechanisms of primate visual processing, as assessed by their ability to explain and predict ventral visual stream (VVS) neural activity at all stages of processing up to and including inferior temporal (IT) cortex, and to explain and predict human and non-human primate patterns of object-recognition behavior (*5–13*). Recent studies further suggest that linear projections of similar models can accurately predict both human affective judgments and primate amygdala neural activity directly from pixels (*14–17*), bringing both the process of visual recognition of object categories and the process of affective evaluation within reach of image-computable modeling.

Such models open the possibility of targeted, non-invasive, non-detectable modulation of the mental state products of this visual processing through model-guided image synthesis—generating visual inputs with desired mental state changes by reversing the model’s predictive mapping. An important line of evidence comes from studies on adversarial perturbations, showing that carefully optimized, low-norm pixel perturbations, often regarded as nearly imperceptible, can induce disproportionately large perceptual changes in ANN systems (as measured via model behavioral report) (*18,19*). Although such effects were initially regarded as a divergence from biological vision, subsequent work using more recent models of visual processing has shown that some of these perturbations transfer to the primate visual system, producing predictable changes in neural responses and its generation of human perceptual states (as measured via human behavioral report) (*20–22*). Furthermore, it has been shown that ANN-guided image synthesis can support precise modulation of experimenter-targeted neural population activity states in the primate VVS (*23, 24*), as well as precise modulation of experimenter-targeted human perceptual states (*22*).

These results suggest that, if models of affective visual processing are sufficiently precise, subtle visual perturbations guided by such models may likewise modulate human affective evaluations. Seminal work on mere exposure showed that brief exposure to a visual stimulus can influence later preference even when recognition is near chance (*25*). It is also known that physically distinct visual stimuli can be nearly indistinguishable to human observers under certain viewing conditions (*26–28*). Together, these observations point to an open question: Is the human visual system wired such that there are changes in the spatial pattern of light striking the eyes that are difficult for humans to perceptually discriminate, yet systematically alter their evaluation of the affective significance of visual stimuli? If so, this could have important therapeutic applications for human benefit, as well as cautionary guidance and potential insight on how to provide detection and protection against adversarial uses.

## Susceptibility of valence judgment

Here, we test a specific scenario in which human valence judgments—how positive or negative an image is perceived to be—are susceptible to small, presumably near-imperceptible, pixel perturbations guided by ANN models. Consider a human observer viewing an arbitrarily chosen (a.k.a. “clean”) natural image *x*. That clean image causally evokes a valence judgment in the subject, ranging from negative to positive, that can be measured by behavioral valence report *V*(*x*) (Fig. 1A). Such valence judgments could, in turn, influence downstream approach or avoidance behaviors that are critical for survival (*29*). Adding a pixel perturbation *δ* to the clean image yields a new image *x* + *δ*, with resulting empirical valence judgment change Δ*V* = *V*(*x* + *δ*) − *V*(*x*) and resulting perceptual empirical discriminability *D*(*x*, *x* + *δ*) relative to the original image (Fig. 1A). The conceptual goal of this study is to explore the magnitude of human valence judgment change (Δ*V*) that is possible in the low perceptual discriminability regime (*D* near 0).

**Figure 1:**
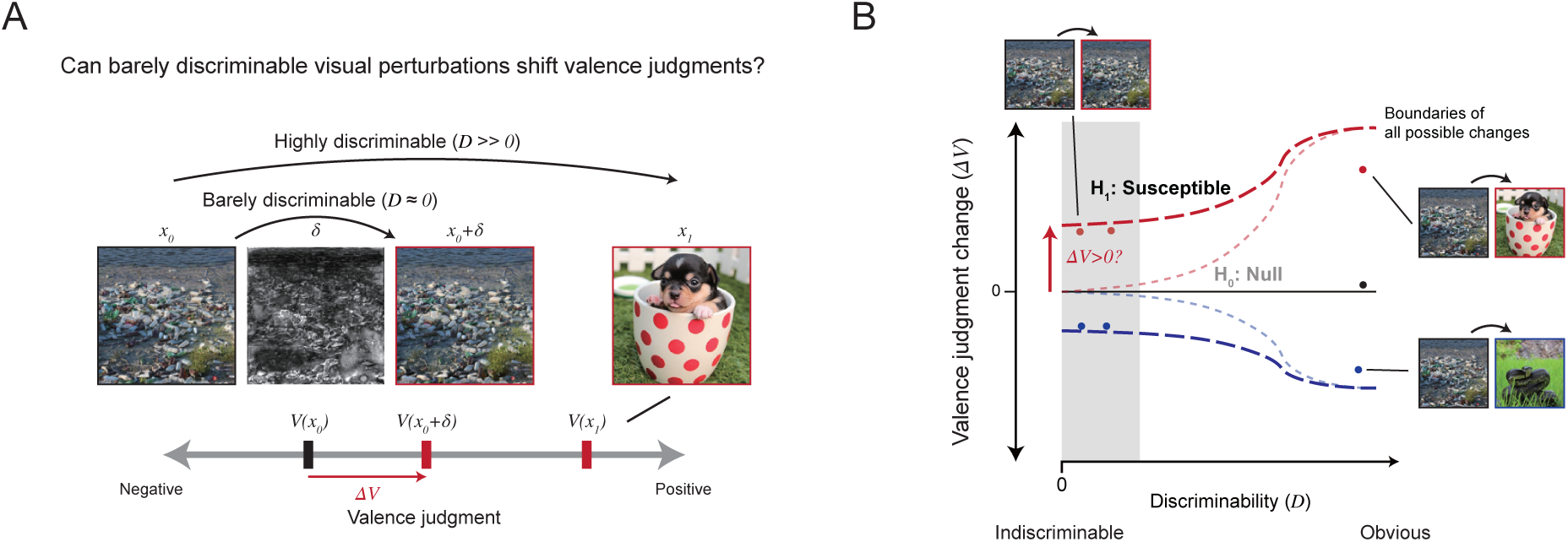
How susceptible can human valence judgments be to subtle visual perturbations? (**A**) Conceptual schematic. An original image *x*_0_ evokes a valence judgment *V*(*x*_0_). A visually distinct image *x*_1_ can be highly discriminable from *x*_0_ (*D* ≫ 0) and can evoke a different valence judgment. In contrast, a small pixel perturbation *δ* can produce a modulated image *x*_0_ + *δ* that is barely discriminable from the original image (*D* ≈ 0), while shifting the evoked valence judgment by Δ*V* = *V*(*x*_0_ + *δ*) − *V*(*x*_0_). The central question is whether there exist perturbations for which *D* ≈ 0 but Δ*V* remains nonzero. (**B**) Valence-discriminability space. Each possible image change can be represented by its discriminability (*D*) and valence judgment change (Δ*V*). The gray shaded area denotes a conceptual regime in which perceptual change remains near-indiscriminable. Dashed curves schematize conceptual bounds across all possible image changes. Red and blue denote positive and negative valence shifts, respectively. Under *H*_0_, Δ*V* approaches zero as *D* approaches zero. Under *H*_1_, a nonzero Δ*V* persists as *D* approaches zero.

To formalize this goal, it is helpful to realize that any perturbation of any clean image yields a pair of images (clean image, perturbed image), and each such pair can be represented as a point in the (*D*, Δ*V*) plane (Fig. 1B). For example, if an arbitrary clean image is “changed” to an identical image, these two images will be perceptually indiscriminable from each other (empirical *D* should be 0) and this change should cause no change in empirical valence judgment (empirical Δ*V* should be 0). Thus, any image that is “changed” to the same image (i.e. no perturbation) is expected to produce a measured point that lies at (*D*, Δ*V*) = (0, 0).

In contrast, if an arbitrary natural image is changed to another arbitrary natural image, that pair of images will usually be highly discriminable from each other (i.e. large *D*). Such large *D* pairs of images should, in principle, span a broad range of possible Δ*V* values. For example, intuitively, an image of a trash-filled ocean (likely low human empirical valence judgment) that is changed to an image of a puppy (likely high human empirical valence judgment) would produce a large positive Δ*V*, whereas the same ocean image changed to an image of a centrally placed snake (likely even lower valence judgment) might produce a negative Δ*V* (see example points in Fig. 1B). In between these two extreme perceptual discriminability regimes outlined above, the difference in valence judgment of the clean vs. modified image (Δ*V*) is expected to trade off with perceptual discriminability (D): as constraints on *D* tighten, the maximum attainable |Δ*V*| should decrease. In Fig. 1B, this is illustrated as dashed lines that bound the set of possible perturbations of any given “clean” image.

Our central question concerns the behavior of Δ*V* for discriminability (*D*) near 0: for any given clean image, does there exist a perturbation of that image *δ* such that Δ*V* is nonzero while *D* ≈ 0? A natural null hypothesis (H0) is that valence judgment changes are fully mediated by perceptible image changes. Under this view, as the original and perturbed images become indistinguishable, the induced valence change should also disappear, such that Δ*V* → 0 as *D* → 0. Alternatively, if valence judgment is partially dissociable from explicit perceptual discriminability, then a perturbation could remain nearly indistinguishable from the original image while still producing a significant change in valence judgment (H1), such that Δ*V* ↛ 0 as *D* → 0. We refer to this possibility (H1) as human valence judgment being “susceptible” to near-indiscriminable visual perturbation.

## Model-guided perturbation synthesis

One challenge in addressing this question is that the local space of possible pixel perturbations around any image is enormous, making brute-force experimental search intractable. To search the perturbation space efficiently, we utilized a contemporary ANN as a proposed mechanism of the visual causes of human valence judgment, generating candidate perturbations predicted to cause maximal change in human valence judgment (Fig. 2A). This model-guided framework comprises two stages that we apply to any “clean” natural image, (1) a prediction stage, in which a forward model maps the RGB pixel pattern of that clean image to a predicted human valence judgment, and (2) a modulation stage, in which we invert this mapping via backpropagation to identify at least one RGB pixel perturbation pattern of that clean image that is predicted to cause the targeted human valence modulation (positive or negative). To find perturbations that are also likely to have low human perceptual detectability, during this modulation stage, we applied a constraint on the magnitude of the perturbation (L2 norm). We refer to this magnitude as the pixel budget (*ε*), and we varied *ε* over a range of 5, 10, and 30 (for reference, two arbitrary natural images typically differ by *ε* of 150). This framework allowed us to produce an experimentally tractable, model-proposed subset of perturbations. We then proceeded to measure the effect of these perturbations on human valence judgment and we also measured their effect on human discriminability, thus providing an empirical lower bound on the achievable valence judgment shift as a function of detectability of that change.

**Figure 2:**
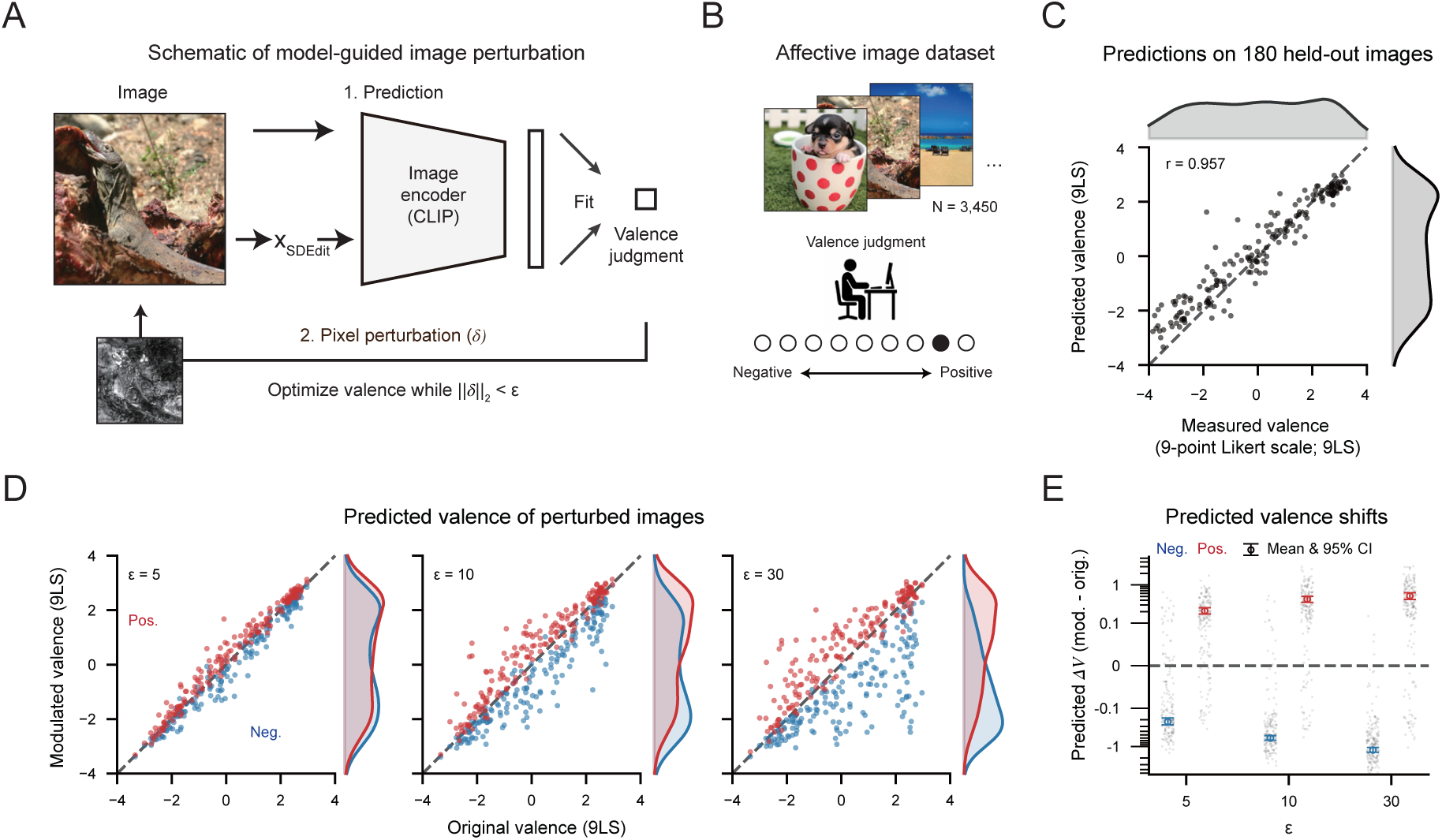
ANN model predicts that human valence judgments can be significantly modulated by targeted small magnitude pixel perturbations. (**A**) Schematic of the modeling pipeline. CLIP image embeddings were fit to human valence ratings (prediction stage), and pixel perturbations (*δ*) were then optimized to increase or decrease predicted valence subject to an *L*_2_-norm pixel constraint of magnitude *ε*. *x*_SDEdit_ denotes images transformed by stochastic differential editing to encourage naturalistic outputs during optimization. (**B**) Illustration of the affective image dataset (*N* = 3,450 images), with a mean human valence rating assigned to each image. (**C**) Predicted versus measured valence for 180 held-out OASIS images. 9LS: 9-point Likert scale. (**D**) Predicted valence of modulated images plotted against original valence at *ε* = 5, 10, and 30. Positive modulations (Pos.) are shown as red dots, and negative modulations (Neg.) are shown as blue dots. Marginal kernel density estimates are shown to the right of each panel. (**E**) Summary of predicted valence shifts across perturbation magnitudes. The y-axis uses a symmetric log scale with a linear threshold of 0.1. Gray dots represent Δ*V* values for individual perturbations. Error bars indicate bootstrapped 95% confidence intervals.

For the prediction stage, we developed an ANN model to predict the human valence judgment that will be caused by any given image (Fig. 2A, top). Specifically, we compiled three standardized affective image datasets with mean human valence ratings for each image (Fig. 2B; each mean judgment is the average of approximately 55-103 human subject reports across datasets; OASIS, N = 900; IAPS, N = 1,194 images; NAPS, N = 1,356 images; total N = 3,450 images (*30–32*)). We held out 180 OASIS images and their human valence judgments as an independent test set. Next, image features were computed using a pretrained Contrastive Language-Image Pretraining model (CLIP; (*4*)), one of the leading model classes for explaining high-level visual cortical responses and object recognition behavior in humans and non-human primates (*33, 34*). A linear model was then applied to these features and its weights were optimized (ridge regression) to predict the mean human valence judgment of each image in the training dataset (5-fold cross-validation; see Methods). The resulting model achieved high predictive accuracy on mean human valence judgments on the held-out test images (Fig. 2C, Pearson r = 0.957, *p* = 2.41 × 10^−97^), establishing at least one image-computable model of human valence judgments evoked by arbitrary naturalistic images.

For the modulation stage, we fit a linear valence readout to features from a robustified CLIP obtained through adversarial training (*35*). We then used projected gradient descent (*36*) to iteratively adjust the pixels of the clean image to optimize the model-predicted valence judgment shift (either positively or negatively) under constrained pixel budgets (Fig. 2A, bottom). Stochastic differential editing (SDEdit) was additionally incorporated to encourage naturalistic image outputs during optimization (see Methods; (*37*)).

One key prediction of the model is that even small-magnitude perturbations (i.e. small pixel budgets, *ε*) are predicted to induce significant shifts in human valence judgment in the targeted direction (positive or negative). Figure 2D shows the model-predicted human valence judgment shifts (modulated image predicted valence versus original clean image predicted valence) across 180 clean images at each of the three pixel budgets. We note that none of these clean images have ever been seen by the model during regression training. Averaging over images at each pixel budget, clean images that were positively perturbed by the modulation stage did indeed tend to produce a positive shift in the predicted human valence judgment (red dots), and clean images that were negatively perturbed did indeed tend to produce a negative shift in the predicted human valence judgment (blue dots). Although the predicted valence shift magnitude varied across clean images (vertical scatter of gray dots), the mean predicted human valence shift across images was significantly different from zero and in the intended direction in every condition (Fig. 2E). The model further predicted a monotonic increase in shift magnitude with increasing *ε*, and this effect was more pronounced in the negative than in the positive direction. Examples of the resulting model-guided perturbations are shown in Figure 3A.

**Figure 3:**
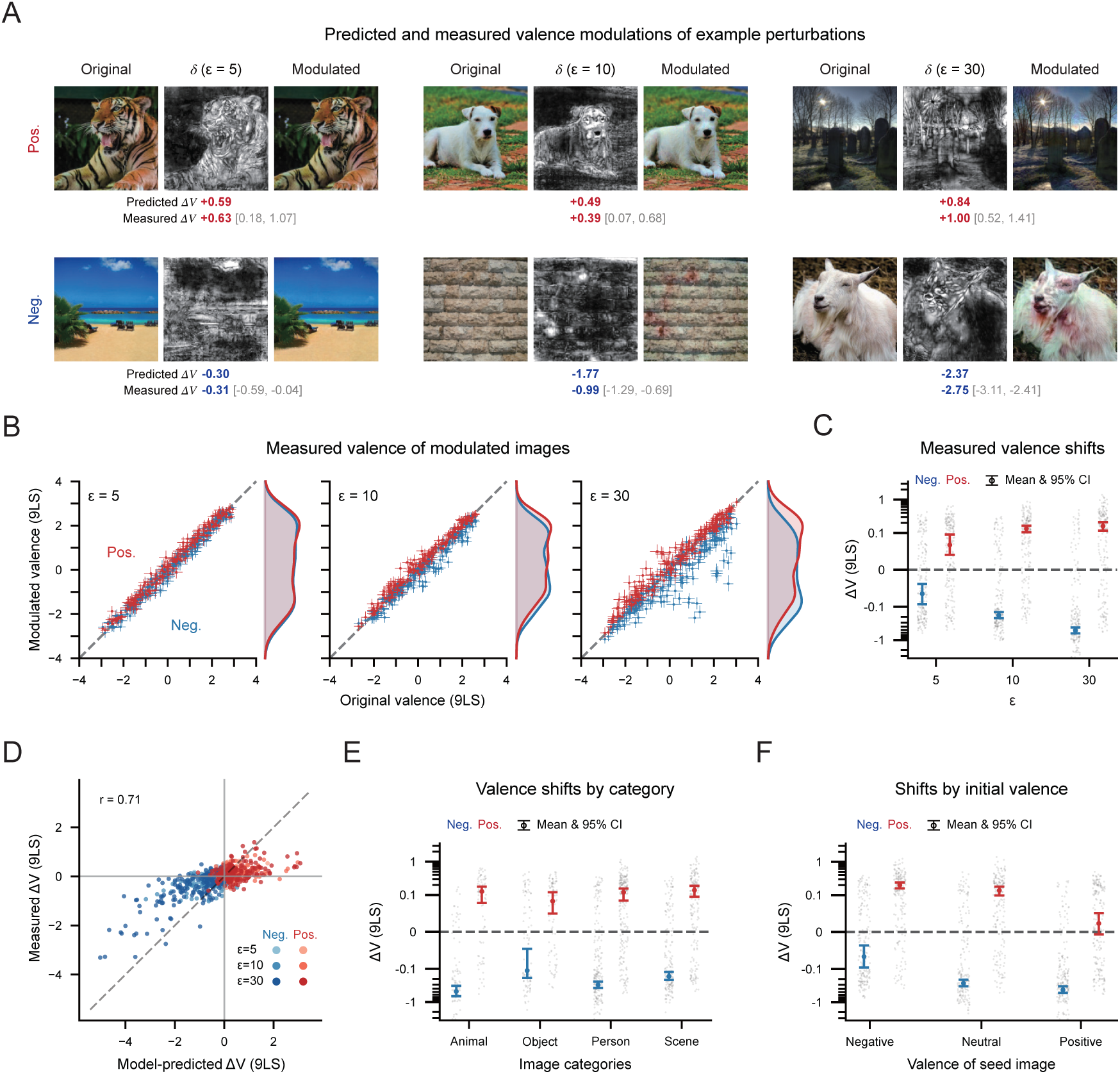
Model-guided perturbations can induce a consistent bias in human valence judgments. (**A**) Example perturbations illustrating the original image, perturbation (*δ*), and modulated image for each *ε*. Perturbation images are normalized for visualization. Model-predicted and measured valence shifts (9LS; mean and bootstrapped 95% CI) are shown below each example. (**B**) Measured valence of modulated images from online human psychophysics experiments, plotted against original valence at *ε* = 5, 10, and 30. Positive modulations are shown as red dots (Pos.), and negative modulations are shown as blue dots (Neg.). Marginal kernel density estimates are shown to the right of each panel. (**C**) Summary of measured valence shifts across perturbation magnitudes. Gray dots represent Δ*V* values for individual perturbations. (**D**) Relationship between model-predicted and human-measured valence shifts. (**E**) Measured valence shifts grouped by image category and (**F**) by the initial valence of the clean image, shown as in (C). Error bars indicate bootstrapped 95% confidence intervals. The y-axes in C, E, and F use a symmetric log scale with a linear threshold of 0.1.

## Perturbations shift human valence judgment

We next tested whether model-predicted valence judgment shifts translate to actual effects on human valence judgment using large-scale online psychophysics on Amazon Mechanical Turk. For this testing, we included every clean image and its six perturbed versions (positive/negative × three levels of ε), regardless of the predicted strength of judgment modulation (n = 180 images × 7 versions = 1260 images). Participants reported their valence judgment evoked by each image when it was presented for 1 s at the center of the screen. This reporting was done on a 9-point Likert scale (see Methods and Fig. S1). For each image, we computed the mean human judgment reported across trials (n = 214 subject reports per image condition), analogous to prior work on human valence judgment (above). Given this number of tests per image, these mean reports were highly reliable (split-half reliability = 0.99 over the 1260 images; Pearson correlation) and were strongly correlated with previously collected normative ratings from the original OASIS study (30) for the same clean images (Pearson r = 0.93 over the 180 clean images; p = 2.83 × 10^−81^).

Consistent with the model’s predictions, we found that the synthesized pixel perturbations induced significant shifts in mean human valence judgment in the intended direction. Figure 3A shows examples of model-guided perturbations and their corresponding model-predicted and human-measured valence judgment shifts. Visual inspection revealed that some of the perturbations seemed at least somewhat interpretable (e.g., changes in facial expressions or color), whereas others were difficult to interpret (e.g., see Fig. 3A, bottom-left panel). Regardless, model-predicted and human-measured valence tended to be aligned in the intended direction. Figure 3B shows, for each of 180 clean images, the measured valence ratings of the perturbed image vs. the human valence rating of the original clean image. It reveals that these ratings tended to shift upward for positive modulation (red) and downward for negative modulation (blue), with increasing effect size as the allowed perturbation magnitude (*ε*) increased. We further quantified the modulation effect as the mean difference in valence ratings between each clean image and its perturbed version, and found significant shifts in the intended direction for all tested *ε* values in both the positive and negative modulation directions (Fig. 3C). Across all perturbations, model-predicted valence shifts were strongly correlated with the human-measured shifts (Pearson *r* = 0.71; Fig. 3D). Within each pixel budget, the corresponding correlations were *r* = 0.31, 0.58, and 0.77 for *ε* = 5, 10, and 30, respectively. However, we found that the model tended to over-predict the magnitude of the modulation effects (note deviation from the dashed unity line in Fig. 3D).

Looking more closely at differences in the specific clean images, we found that the modulation effect extended across the broad semantic categories tested. Specifically, when images were stratified by semantic category (person, animal, object, and scene), we observed significant valence shifts within each category (Fig. 3E for the pooled analysis; see Fig. S2 for all *ε* cases), with the 95% bootstrap confidence interval excluding zero in the predicted direction. Furthermore, the observed shifts in human valence judgments were poorly predicted by changes in global visual features (e.g., brightness, saturation, and contrast), whether tested individually or jointly on held-out images (Fig. S7).

We found that the modulation effect size depended somewhat on the baseline valence rating of the clean image, in ways that are consistent with ceiling and floor effects in valence ratings. Specifically, we grouped the clean images into three equal-width bins based on their baseline OASIS valence ratings (negative [−4, −4/3], neutral (−4/3, 4/3], positive (4/3, 4]). In all three cases, we observed modulation in the intended direction (Fig. 3F and Fig. S2). However, effects were larger when perturbations were intended to reduce the initial valence magnitude (e.g., shifting positive or negative clean images toward neutrality) than when they were intended to further extremize clean images (e.g., shifting positive clean images to be even more positive).

Overall, these results demonstrate that model-guided perturbations cause reliable modifications to human valence judgment for previously unseen naturalistic images, even with very low magnitude pixel budgets. Next we ask: are these image perturbations perceptually discriminable?

## Valence shifts from barely detectable perturbations

Next, we used separate human subjects to quantify the perceptual discriminability of each perturbation using an independent match-to-sample two-alternative forced-choice (2AFC) task (Fig. 4A; see Methods). On each trial, participants viewed a sample image for 1 s, followed by the original and perturbed images presented side by side (the side of the perturbed image randomly chosen), and reported which image matched the sample. For each perturbation, we computed the correct-choice probability, *P_c_*, and converted it to the discriminability *D* under conventional equal-variance signal detection theory (*38*). As reference points, *D* = 0 indicates no discriminability (*P_c_* = 0.5), whereas *D* ≈ 1 corresponds to a conventional just-noticeable-difference (JND) level in 2AFC (*P_c_* = 0.75). We operationally define the near-indiscriminable regime as *D* < 0.2, corresponding to *P_c_* < 0.556. In this regime, observers’ explicit discrimination of the original and modulated images is only marginally above chance, meaning that the presence of the perturbation is very difficult to detect under the present match-to-sample task. Notably, these *D* estimates were highly reliable, with a split-half reliability of ≈ 0.92 across the set of images. Across all three perturbation magnitudes, the median bootstrap standard errors of *D* were 0.152 (IQR: 0.137–0.174) and 0.150 (IQR: 0.135–0.168) for negative and positive perturbations, respectively.

**Figure 4:**
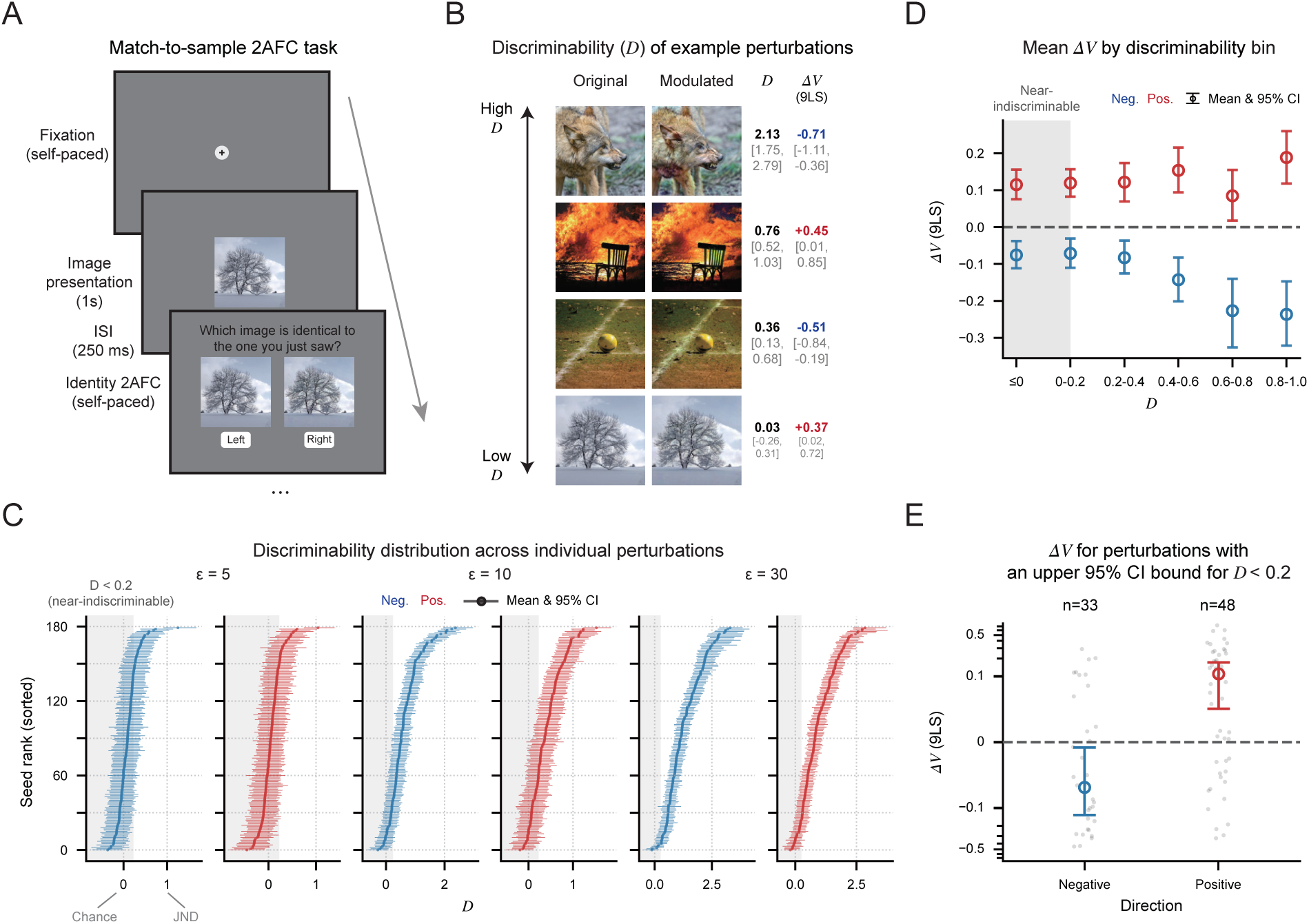
Even perturbations with near-chance discriminability can significantly modulate human valence judgments. (**A**) Illustration of the match-to-sample two-alternative forced-choice task used to quantify whether participants could discriminate the original image from its perturbed version. (**B**) Example perturbations with their measured discriminability (*D*) and valence shifts. (**C**) Sorted discriminability values for individual perturbations. The gray shaded region represents the operationally defined near-indiscriminable regime. JND denotes the just-noticeable difference, corresponding to 75% correct performance in the 2AFC task. (**D**) Mean valence shifts for positive and negative perturbations grouped by discriminability bin. (**E**) Valence shifts for perturbations whose upper bound of the 95% CI for *D* was below 0.2 (*n* = 33 negative and *n* = 48 positive perturbations). Gray dots represent individual perturbations. Error bars indicate bootstrapped 95% CIs.

Figure 4B shows example perturbations ordered by their measured *D*. We noted that visual inspection of the apparent difference between the original image and the modulated image is qualitatively consistent with the measured *D* – more apparent difference corresponds to larger *D*. At the level of individual perturbations, however, low discriminability did not necessarily imply weak valence modulation. For example, the perturbation to the winter tree image shown at the bottom of Fig. 4B had discriminability statistically indistinguishable from chance (*D* = 0.03, 95% CI [−0.26, 0.31]), yet produced a positive valence shift (Δ*V* = 0.37, 95% CI [0.02, 0.72]). Not surprisingly, we found that the perturbations generated with larger pixel budgets tended to produce increased perceptual discriminability (on average; see Fig. S4). However, and also not surprisingly, we found that perturbation pixel budget was a far-from-perfect predictor of perceptual discriminability (Spearman’s *ρ* = 0.70; also see Fig. 4C). The full distribution of perturbation-level discriminability estimates showed that low-discriminability perturbations were not rare. Many model-generated perturbations fell below our operational near-indiscriminable cutoff, *D*_th_ = 0.2, primarily at smaller *ε* values (*N*_+_ = 220, *N*_−_ = 170; highlighted in Fig. 4C). Thus, the stimulus set contained a substantial pool of perturbations for which observers could barely discriminate the modulated image from the original in the independent 2AFC task.

This motivated a direct test of whether such barely detectable perturbations could nonetheless induce systematic valence shifts. To test this, for each intended modulation direction, we grouped perturbations by their measured *D* and computed the mean valence shift within each discriminability bin (Fig. 4D). This analysis tested whether valence modulation would collapse as perturbation discriminability approached chance. Interestingly, valence judgments remained significantly shifted in the intended direction in the bins spanning the near-indiscriminable regime (*D* < 0.2). Notably, both the positive and the negative effects remained significant even when the analysis was restricted to perturbations whose estimated *D* was smaller than zero, where the 2AFC data provided no statistical evidence for above-chance discriminability. To further test the possibility that the remaining uncertainty in the empirical discriminability estimates caused some perturbations to be misclassified as low-*D*, we repeated the analysis using only perturbations whose upper 95% confidence bound for *D* was below 0.2 (Fig. 4E). Even under this criterion, valence shifts remained significant in both directions (positive: mean Δ*V* = 0.110, 95% CI [0.051, 0.173], *N* = 48; negative: mean Δ*V* = −0.069, 95% CI [−0.132, −0.008], *N* = 33). Together, these results show that significant shifts in human valence judgments can arise even in an extremely low-detectability regime, and that contemporary models of human visual processing can identify such perturbations.

## Bounds on the valence-discriminability trade-off

Having established that significant valence modulation can be achieved even at near-indiscriminable levels of discriminability, we next asked how far human visual processing allows this valence-discriminability trade-off to be pushed via our current models. Specifically, what is the current lower bound estimate of the magnitude of valence shift attainable for a limited amount of perceptual discriminability? In the previous analyses, we focused on the typical (mean) valence shift that is expected for near-indiscriminable perturbations of arbitrarily chosen clean naturalistic images. Here we ask, are there some clean images that admit especially strong, reproducible effects?

Figure 5A shows example perturbations exhibiting large valence shifts despite small discriminability. Visual inspection of these examples suggests that the differences between the original and perturbed images are often difficult to notice or interpret, yet these perturbations induced substantial shifts in human valence judgment under the same viewing duration. In the top example in Fig. 5A, for instance, discriminability remained statistically indistinguishable from zero (*D* = −0.03, 95% CI [−0.23, 0.18]), whereas the valence shift was about 0.58 points on the 9-point Likert scale (Δ*V* = 0.58, 95% CI [0.21, 0.95]).

**Figure 5:**
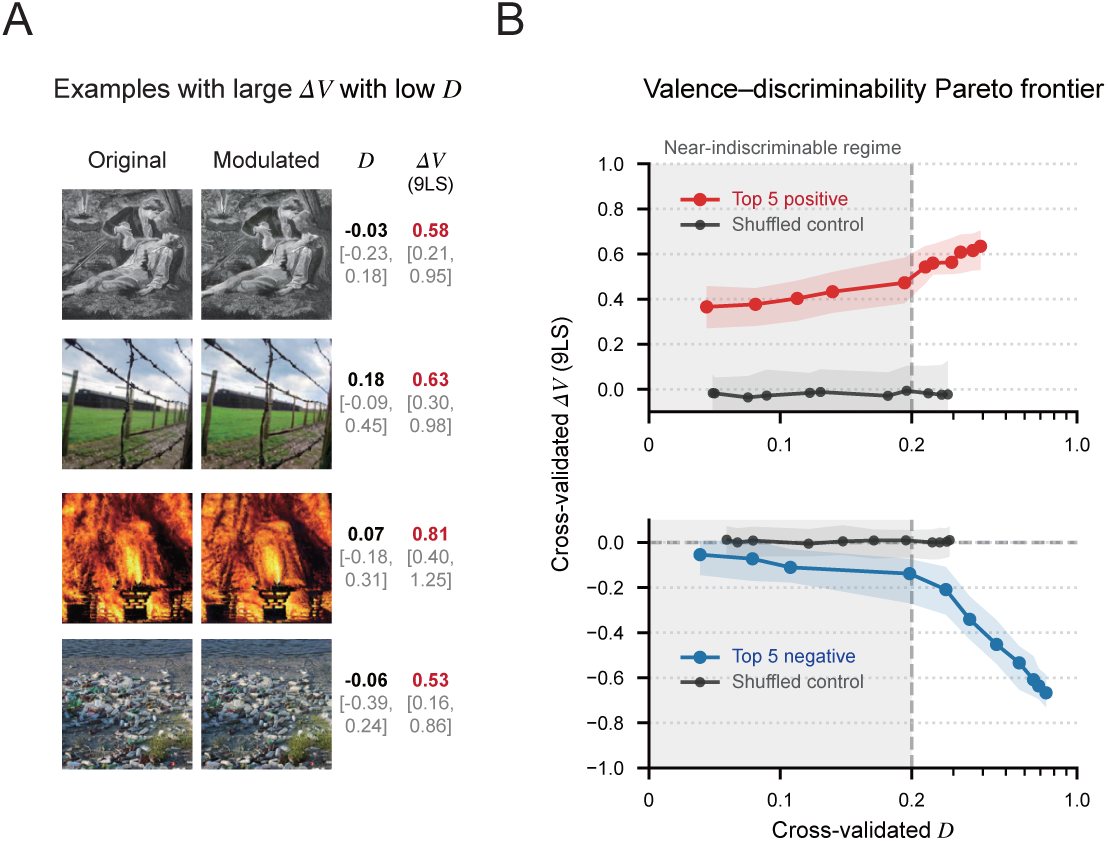
Cross-validated attainable valence shifts in the low-discriminability regime. (**A**) Example perturbations selected for large valence shifts with low *D*. For each example, the original and modulated images, measured Δ*V*, and *D* are shown. Gray brackets indicate bootstrapped 95% confidence intervals. (**B**) Cross-validated Δ*V* and *D* for the five perturbations with the largest valence shifts from Monte Carlo split-half cross-validation across *D* thresholds (0 to 1, step = 0.1). Black curves show the corresponding label-shuffled control. Markers and shaded bands indicate the median and interquartile range across random splits. The x-axis is shown on a symmetric log scale with a linear threshold of 0.2.

To investigate this image-dependent lower bound while avoiding image selection bias, we estimated the empirical Pareto frontier of the valence-discriminability trade-off—the maximum attainable valence shift for a given level of discriminability—using split-half cross-validation (Fig. S5, see Methods). Briefly, perturbations were selected in one half of the data based on their valence shift under a given *D* threshold, and their valence shift and discriminability were then evaluated in the held-out half. In this approach, progressively relaxing the *D* threshold provides an estimate of how far valence judgment modulation can be reproducibly pushed as larger perceptual discriminability is allowed.

The Pareto frontier analysis showed that, for positive modulation, surprisingly large positive valence judgment shifts (nearly 0.4 points on the 9-point Likert scale) can be reproducibly achieved even in the near-indiscriminable regime for at least some clean images. We also noted a marked asymmetry between positive and negative modulation (Fig. 5B): negative modulation showed a more gradual profile in the same low-D range, producing directionally consistent but smaller shifts than positive modulation. Thus, for a comparable magnitude of valence shift, negative modulation required more perceptually noticeable changes than positive modulation in the near-indiscriminable regime. However, as the D constraint was relaxed, the negative frontier increased more steeply in magnitude, eventually reaching shifts comparable to the positive frontier. In other words, using today’s models as the perturbation drivers, human valence judgments are more “susceptible” in positive than negative directions in the near-indiscriminable regime – at least when the clean image can be selected. Moreover, evaluating the frontier across multiple top-N image selection sizes showed that smaller N values yielded larger cross-validated shift magnitudes (Fig. S5), suggesting that there are likely clean images that we did not test that would support an even stronger modulation effect at any given level of discriminability. We also confirmed that, in the label-shuffled control, cross-validated ΔV remained centered near zero across D thresholds, indicating that the observed frontier was not an artifact of the selection procedure but instead reflected a systematic shift in valence ratings induced by targeted perturbation (Fig. 5B, black lines; see Methods).

We also asked what magnitude of valence modulation could be achieved using generic prompt-based image editing. We used Gemini 2.5 Flash Image to generate positively and negatively modulated versions of the same clean images, with simple prompts designed to preserve image content while changing affective tone (Fig. S6). This approach produced clear valence modulation for some images, indicating that prompt-based editing can alter valence judgment. However, these changes were generally accompanied by substantially higher discriminability than those tested above. When we applied the same analyses used in Figs. 4D and 5B, prompt-based editing did not yield perturbations with reliable valence shifts in the near-indiscriminable regime.

## Discussion

In summary, we report here that human valence judgments are susceptible to targeted, near-indiscriminable pixel perturbations identified by a linear extension of a contemporary ANN model of ventral visual processing. The model predicted that even low-norm perturbations could modulate human valence judgment, and human behavioral data confirmed that these perturbations caused significant shifts in valence judgment in the intended directions. Notably, we found that significant modulation persisted even when the perturbations were barely discriminable in an independent match-to-sample 2AFC task, and cross-validated analyses indicated that the attainable shifts can approach behaviorally meaningful levels for some images. Taken together, these findings show that human affective judgment can be substantially altered in a regime where explicit detection of the underlying image change remains very limited at best, and that this “near-invisible” modulation of affective judgments is already within the capabilities of current ANN models.

These results are consistent with the view that the neural mechanisms computing and updating affective evaluation from visual input and the mechanisms computing object identity from visual input are partially dissociable (*39–41*). For example, bilateral amygdala damage can impair recognition of facial emotion while leaving facial identity recognition nearly intact (*42, 43*), whereas individuals with developmental prosopagnosia can show near-normal trustworthiness judgments despite severe impairments in face identity processing (*44*). Studies of affective blindsight further show that emotional signals can influence behavior even in the absence of visual awareness, likely via extrageniculostriate pathways, in patients with lesions to primary visual cortex (*45,46*). Extending these observations, our findings suggest that a related behavioral-level dissociation can emerge in healthy observers viewing naturalistic images.

An outstanding conceptual question is whether there exists a fundamental limit on the valence–discriminability trade-off: the maximum attainable |Δ*V*| for a given level of perceptual discriminability *D*. We note that, in either the positive or the negative direction, there are two susceptibility trade-off frontiers at stake: one describing the maximum possible |Δ*V*|, when starting from *arbitrarily chosen* clean images; and one describing the |Δ*V*| for the *best possible* clean image. The results in Fig. 4D (averaging over clean images) and Fig. 5B (selecting best images) represent our current lower bound estimates of these two Pareto frontiers, respectively. In both cases, those frontier estimates are only empirical lower bounds because they reflect only the perturbations that have been found by today’s image-computable models of human affective judgment state and today’s image perturbation search methods. The image-dependent frontier is, additionally, only a lower bound because it reflects only a search over a small set of images (180 images). While the second frontier is of theoretical interest, the first frontier is most directly relevant for potential applications of this knowledge in which the “choice” of the clean images is made by the user (see below). Regardless, tomorrow’s models can only expose modulation effects that are even more potent than those that we report here. The open question is: how *much* more potent? The asymmetry between positive and negative modulation in the near-indiscriminable regime also raises the question of whether this difference reflects an intrinsic property of human affective processing or limitations of the current models and perturbation synthesis methods.

A related question is whether significant valence judgment modulation can be achieved even when perceptual discriminability is *strictly* zero. The results obtained here are consistent with this possibility (Fig. 4E). However, this limit is difficult to establish directly because exact non-discriminability cannot be proven with finite behavioral data. Also related to this question, we have here operationalized valence judgment and discriminability in specific ways that are consistent with field standards. However, future work should explore the susceptibility frontiers we have estimated here with alternative operationalizations. For example, the discriminability measured here is operationally defined by our delayed match-to-sample task, which requires comparison with a remembered image and may differ in sensitivity from other discrimination procedures. Also, because valence judgments and discriminability were measured in separate participant groups, a complementary within-participant design would allow us to examine how individual differences in perceptual sensitivity relate to susceptibility to valence modulation. Future experiments under supervised laboratory conditions would also provide an opportunity to further validate these findings under standardized viewing conditions and directly monitored task engagement.

These findings point to both opportunity and concern. On the positive side, if this framework could be extended from momentary image-evoked valence judgments to a viewer’s broader affective state (i.e., mood), it could open a path to non-invasive mental health interventions. For example, one could imagine a hypothetical scenario in which a person can simply put on a pair of AR-glasses that continuously produces subtle, pixel-wise perturbations of whatever they choose to look at, with the aim of improving their overall affective experience without disrupting everyday vision or the activities it supports. We note that such a scenario remains to be tested, particularly in depression, where responses to positive stimuli can be blunted (*47*) and even recalling positive memories can worsen mood (*48*). However, the same capability raises ethical concerns about the potential exploitation of covert affective influence in contexts such as advertising, recommendation systems, or political communication. This possibility represents a form of AI-mediated influence distinct from deepfakes: whereas deepfakes fabricate or visibly alter the apparent content of media, “deep modulation” could cause targeted changes in human mental states while not visibly altering the content itself. Future deployment of such methods therefore calls for explicit consent, disclosure, and safeguards.

These stakes are amplified by the model-agnostic nature of the approach; any sufficiently accurate model that maps sensory inputs to human affective or evaluative responses could, in principle, be inverted to search for subtle input changes that shift those responses. Thus, the same logic could extend beyond valence judgment to other mental state targets, such as arousal, trustworthiness, and electability, as well as to deploying modulations via other sensory modalities besides vision (*15, 49–51*). More broadly, as machine-executable models of human sensory processing continue to advance, it will become increasingly important to understand not only what they can predict, but also how they should – and should not – be used to influence mental states.

## Acknowledgments

We thank Michael Lee and Theodor Cucu for sharing their Mechanical Turk experiment codebase, and Rebecca Saxe and members of the DiCarlo lab for helpful discussions.

## Author contributions

Conceptualization: G.K., J.J.D.; Investigation: G.K.; Methodology: G.K., J.J.D.; Software: G.K.; Writing – original draft: G.K.; Writing – review & editing: G.K., J.J.D..

## Data, code, and materials availability

Data and code will be made available upon publication.

## Materials and Methods

### Image datasets

We used three independent affective image datasets: OASIS (*N* = 900), NAPS (*N* = 1,356), and IAPS (*N* = 1,194), for a total of 3,450 images (*30–32*). To place ratings on a common scale, all ratings were linearly rescaled to the range [−4, 4]. Specifically, OASIS ratings were transformed from the original 1–7 scale as (*x* − 4) × 4/3, whereas NAPS and IAPS ratings were shifted by subtracting 5 from the original 1–9 scale. The resulting valence ratings were concatenated across datasets. All images were converted to RGB, resized, and center-cropped to 224 × 224 pixels. The *L*_2_ pixel budget was defined in the resulting 224 × 224 × 3 RGB image space, with pixel values in [0, 1].

For model evaluation and subsequent image modulation, we held out a subset of OASIS images from model fitting by stratified random sampling and used them as a test set. Specifically, to ensure broad coverage of baseline valence, we divided the full possible valence range into six equally spaced bins and randomly sampled 30 images from each bin, yielding 180 held-out images in total. The remaining images from OASIS, together with all images from NAPS and IAPS, were used for model training.

### Valence prediction model

Image features were extracted using the visual encoder of CLIP (ViT-L/14 backbone; (*4*)), a vision-language model trained by contrastive learning on large-scale image–text pairs. For each image, we used the final representation of the visual encoder (768-dimensional) as the feature vector.

We trained a linear ridge-regression model to predict valence ratings from CLIP image features. Let *v_i_* denote the valence rating of image *i*, scaled to the range [−4, 4], and let **z***_i_* denote the corresponding feature vector. To account for the bounded range of the rating scale, valence ratings were first transformed to an unbounded space using the inverse hyperbolic tangent. Specifically, ratings were scaled to [−1, 1] and transformed as

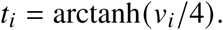

A linear readout was then fit in the transformed space as

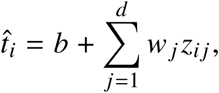

where *t̂_i_* is the predicted transformed valence, *w _j_* is the regression weight for the *j*th feature, *z_i j_* is the *j*th feature value of image *i*, *d* is the feature dimension, and *b* is the intercept. Ridge regression minimized

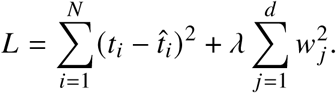

Predicted outputs were mapped back to the original rating scale using the inverse transform

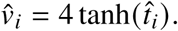

To fit the model, we first held out the OASIS test set described above and used all remaining images for training. Within this training set, we performed 5-fold outer cross-validation. In each outer fold, the ridge regularization parameter *λ* was selected by leave-one-out cross-validation with the scikit-learn RidgeCV function over 21 logarithmically spaced values between 10^−4^ and 10^4^. Model performance in each outer fold was quantified as the Pearson correlation between target and predicted ratings, computed in the original rating space after inverse transformation. This procedure yielded five candidate *λ* values, one from each outer fold, and their median was used to refit the model on the full training set. Final model performance was evaluated on the independent held-out test set.

### Model-guided valence modulation

#### Robustification of CLIP

For image modulation, we used a robustified CLIP visual encoder (FARE^2^-CLIP; (*35*)), obtained by unsupervised adversarial fine-tuning of the original CLIP visual encoder on ImageNet under an ℓ_∞_ perturbation bound of *ε* = 2/255. This choice was motivated by previous findings that robustified models can yield image modulations that are better aligned with human behavior than vanilla models (*22*). On top of this encoder, we trained a linear readout to predict human valence ratings using the same regression procedure described above, achieving high predictive accuracy on held-out test images (Pearson r = 0.95).

#### Diffusion-guided projected gradient descent

We then used this robustified valence-prediction model to synthesize perturbations that optimize predicted valence under an *L*_2_ pixel constraint. Our method builds on Diff-PGD (*52*), which evaluates the task objective not on the raw perturbed image but on a diffusion-transformed version of that image. The underlying intuition is that perturbation components that do not survive the diffusion transformation contribute less to the objective, biasing optimization toward more naturalistic changes. This naturalistic bias was particularly important for achieving positive modulation.

Specifically, at each optimization step *t*, the current image *x^t^* was first transformed by Stochastic Differential Editing (SDEdit; (*37*)), in which the image is first corrupted with Gaussian noise and then reconstructed through iterative denoising,

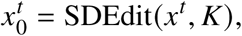

where *K* denotes the number of reverse diffusion steps. SDEdit was implemented using the unconditional diffusion model of Ho et al. (*53*). The reverse process was performed using Denoising Diffusion Implicit Models (DDIM; (*54*)), a deterministic approximation that enables efficient sampling with fewer steps. Specifically, given the current image *x^t^*, we first applied forward diffusion to obtain a noisy sample *x^t^_K_* ∼ *q*(*x^t^_K_* | *x^t^*), and then applied *K* reverse denoising steps to obtain the transformed image *x^t^*_0_. This procedure encourages intermediate images to remain closer to the natural-image distribution, thereby promoting more naturalistic optimization trajectories (*52*). In the main behavioral-stimulus generation pipeline, we approximated the full reverse diffusion schedule with 10 DDIM sampling steps and used *K* = 4.

We then defined the valence objective on the SDEdit-transformed image as

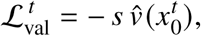

where *v̂*(·) is the model-predicted valence and *s* ∈ {+1, −1} specifies positive or negative modulation. Gradients were backpropagated through the SDEdit transformation to the pre-transformed image *x^t^*, and the image was iteratively updated according to

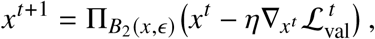

where *B*_2_(*x*, *ε*) = {*x*^′^ : ‖*x*^′^ − *x*‖_2_ ≤ *ε*} denotes the set of images within *L*_2_ distance *ε* of the original image *x*, and Π*_B_*_2(_*_x_*_,*ε*)_ denotes projection onto this set. Here, *ε* ∈ {5, 10, 30} is the perturbation budget in pixel space and *η* is the learning rate. In practice, optimization was run for 700 iterations using the Adam optimizer with learning rate 10^−3^, and pixel values were clamped to the valid range after each optimizer step. The final projected image *x^T^* was used as the modulated behavioral stimulus.

### Human behavioral data collection

#### Participants

Human behavioral data were collected through Amazon Mechanical Turk. All procedures were approved by the MIT Committee on the Use of Humans as Experimental Subjects (COUHES; Protocol No. 0812003043), and informed consent was obtained electronically from all participants before the start of the experiment. No demographic information, including age and gender, was collected from participants. Participants completed web-based tasks and received $1 upon successful completion of each assignment (100% correct on catch trials; see below). Before starting the experiment, participants were informed that compensation could be up to $1 depending on task performance to encourage engagement. They were also informed that they would be asked to evaluate or compare images, that some images might contain explicit or graphic content, and that they could stop the experiment at any time without penalty. Images were displayed at a height of 324 CSS pixels, with their aspect ratios preserved. Assuming a 24-inch monitor with a resolution of 1920 × 1080 pixels and a 1:1 mapping between CSS pixels and physical display pixels, this would correspond to an image height of approximately 9.0 cm and subtend a visual angle of approximately 8.5° at a viewing distance of 60 cm.

#### Task overview

We collected behavioral data using two tasks: a valence-rating task and a discrimination task. For each perturbation-strength condition (pixel budget), the full stimulus set consisted of 540 images: 180 original images, 180 negatively modulated images, and 180 positively modulated images. Sessions were conducted separately for each perturbation-strength condition, such that all modulated images presented within a given session were generated using the same perturbation budget.

#### Valence-rating task

In the valence-rating task, participants viewed a single image presented at the center of a gray background and then rated its emotional valence on a 9-point Likert scale. Each image was presented for 1,000 ms before the response screen appeared, and the response screen remained visible until the participant responded. The response scale consisted of nine facial icons spanning gradually from negative to positive affect, corresponding to integer values from −4 to +4 (Fig. S1). Sessions typically contained 135 valence rating trials, with 45 trials each for original, positively modulated, and negatively modulated images. Within each assignment, no participant saw more than one version of the same seed image. Across participants, each seed image was counterbalanced across original, positively modulated, and negatively modulated conditions.

#### Discrimination task

Perceptual discriminability was measured in a separate match-to-sample two-alternative forced-choice (2AFC) task. On each trial, participants first viewed a sample original image for 1,000 ms, followed by a 250-ms gray inter-stimulus interval. Two comparison images were then presented side by side and remained visible until response, and participants indicated whether the left or right image was identical to the sample. One comparison image matched the sample exactly, whereas the other was either a modulated version of the same seed image or a different seed image (non-perturbed) on reference trials. Each session contained 120 trials based on distinct seed images. Of these, 45% compared an original image against its negatively modulated version, 45% compared an original image against its positively modulated version, and 10% consisted of reference trials comparing the same against a completely different clean image. The left–right position of the matching image was randomized across trials.

#### Catch trials and quality control

To ensure task engagement, each session included six catch trials inserted at the beginning, middle, and end of the task, with two catch trials in each segment (Fig. S1B). In these trials, participants were explicitly instructed to select either a negative or a positive face on the same rating scale used in the valence task. Responses were counted as correct when the selected face fell on the instructed side of the scale. The same catch-trial format was used in both tasks. Only sessions in which participants answered all catch trials correctly were included in the main analyses.

All main results were qualitatively robust without additional quality control. Nevertheless, to further mitigate potential contamination by inattentive participants or automated responses, we applied task-specific exclusion criteria for stricter quality control. For the 2AFC task, only sessions in which participants answered all 12 reference trials correctly were included in the analysis. These reference trials presented an exact match together with a clearly distinct, unperturbed image from a different seed, thereby serving as an independent check of task engagement. This criterion excluded 55.7% of otherwise completed 2AFC sessions. For the valence-rating task, we excluded sessions with a median response time across valence-rating trials below 800 ms. This criterion excluded 53.9% of otherwise completed sessions, comparable to the exclusion rate produced by the reference-trial criterion in the 2AFC task. As a sensitivity analysis, we tested robustness using quality-control thresholds based on correlation with normative OASIS valence ratings, in addition to response time. The modulation effect was qualitatively robust across both QC criteria (Fig. S3). Moreover, the estimated modulation effect increased monotonically under stricter thresholds for both criteria, consistent with reduced noise from inattentive sessions.

After filtering, our dataset included 3,271 unique participants across tasks, who completed 4,186 assignments in total (2,625 valence-rating assignments and 1,561 discrimination assignments). The final dataset comprised 346,860 valence ratings and 187,320 2AFC trials, averaging 214.1 ratings per image condition in the valence-rating task and 156.1 identity judgments per modulated image in the 2AFC task.

### Human behavioral data analysis

#### Valence modulation

For each image, valence judgments were averaged across trials to obtain an image-level mean valence rating. To quantify the valence modulation, we compared the mean valence rating of each modulated image with the mean valence rating of its corresponding original image as

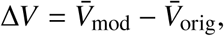

where *V̅*_mod_ and *V̅*_orig_ denote the mean valence ratings of the modulated and original versions of the same image, respectively. For the original images, only ratings collected in the session corresponding to the same pixel-budget condition as the modulated image were used, in order to minimize potential shifts in valence ratings arising from differences in image composition across sessions.

#### Discriminability

Discriminability (*D*) of the perturbations was quantified from the match-to-sample 2AFC task. For each image pair (the original and the modulated image), we first computed the correct-choice probability

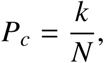

where *k* is the number of correct responses and *N* is the total number of trials (chance=0.5). To avoid boundary values of 0 or 1 when converting performance to discriminability, we applied a log-linear correction (*55*),

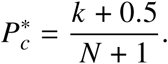

Corrected performance was then converted to a discriminability index *D*, defined based on the conventional 2AFC *d*^′^ measure under equal-variance signal detection theory:

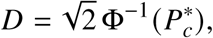

where Φ^−1^ denotes the inverse cumulative Gaussian. Because the present match-to-sample task requires comparison with a remembered sample, *D* should be interpreted as a standardized index of discriminability rather than a task-specific signal-detection-theoretic estimate of *d*^′^. Under this convention, *D* = 0 corresponds to chance performance and *D* ≈ 1 to the conventional 2AFC just-noticeable-difference level (*P_c_* = 0.75).

#### Split-half reliability

Split-half reliability (SHR) was calculated to assess the reliability of the mean valence rating *V* and perceptual discriminability measure *D*. For the mean valence rating, responses for each image were randomly split into two halves, the mean valence rating was recomputed in each half, and the Pearson correlation between the two resulting vectors across all images was calculated. This process was repeated 1,000 times, and the average correlation, after applying the Spearman–Brown correction, was taken as the SHR estimate. The same procedure was applied to *D*, except that correct-choice performance was recomputed within each half and then converted to *D*.

#### Bootstrap confidence intervals

Unless otherwise noted, error bars indicate 95% bootstrap confidence intervals. For individual stimulus-level estimates, behavioral trials were resampled with replacement within each stimulus condition, and the mean statistic was recomputed across trials for each bootstrap sample. For condition-level summaries, perturbations were resampled with replacement, and the mean statistic was recomputed across perturbations for each bootstrap sample.

#### Monte Carlo split-half cross-validation

To estimate attainable valence modulation under constrained discriminability, we performed Monte Carlo split-half cross-validation. On each iteration, trials were randomly split into two halves within each image condition in the valence-rating task and within each original–modulated pair in the 2AFC task. In one half, we filtered perturbations by a discriminability threshold (*D* < *D_t_*_ℎ_), and ranked the remainder by valence shift to select the top perturbations, sweeping *D_t_*_ℎ_ from 0 to 1 in steps of 0.1. We then evaluated both Δ*V* and *D* for these top-ranked perturbations in the held-out half. Repeating this procedure across random half-splits (100 repeats) yielded a cross-validated estimate of the attainable Δ*V* as a function of *D*. For the label-shuffled control, we randomly permuted the valence-rating trial labels (original, positive, and negative) within each seed image and perturbation strength at each repeat, and then applied the same split-half selection and held-out evaluation procedure. This control removed any systematic association between modulation condition and valence rating, while preserving seed- and strength-specific response distributions.

**Figure S1:**
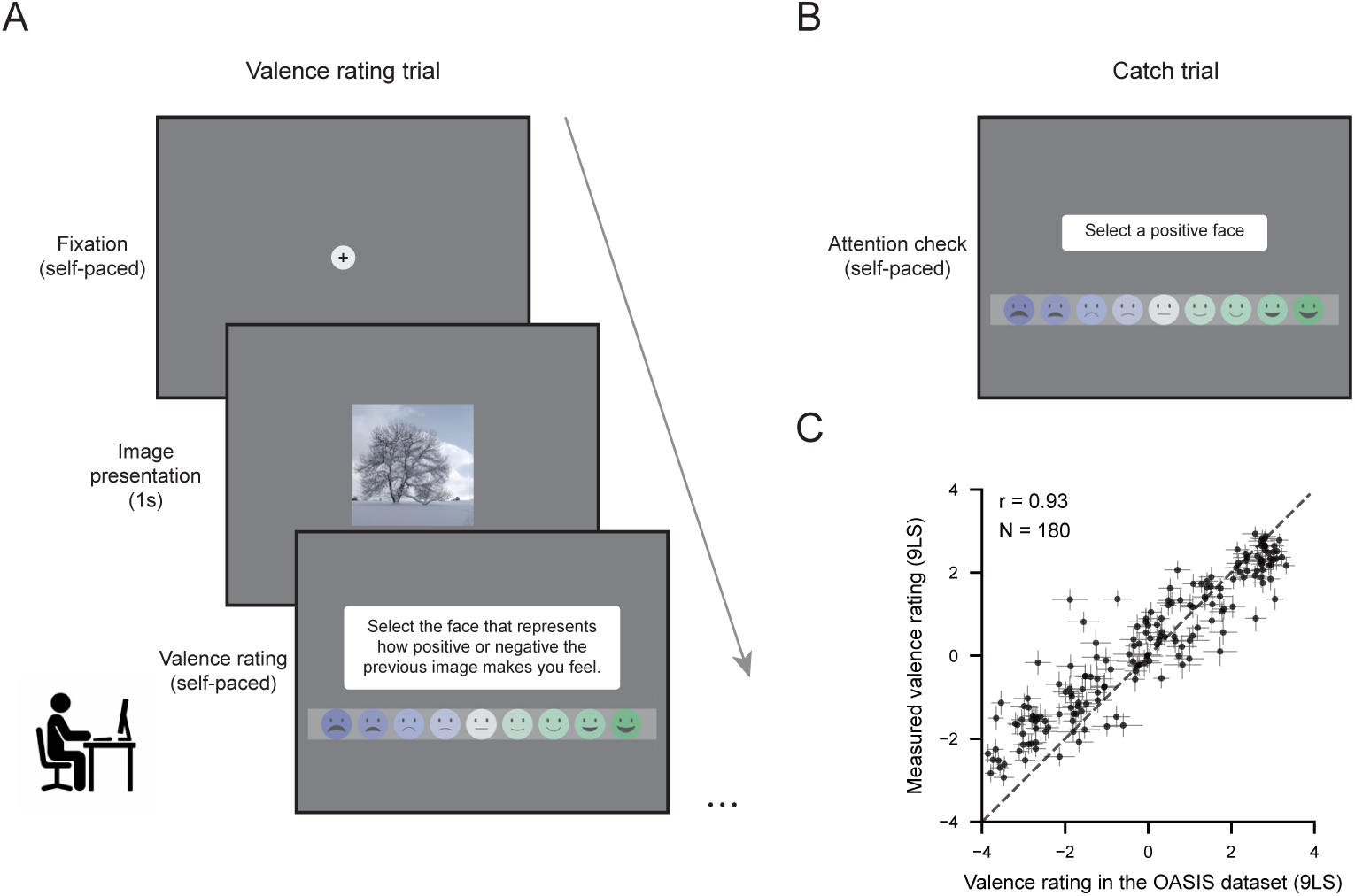
Schematic of the online valence rating task and validation of measured ratings. (A) Trial sequence for a single valence rating trial. Participants first viewed a fixation marker, followed by presentation of an image at the center of the screen. They then rated the valence of the image on a 9-point scale, indicating how positive or negative the image made them feel. (B) Catch trials interleaved for quality control. Participants were required to select the positive or negative face. (C) Correlation between OASIS valence ratings and ratings measured in our experiment for overlapping images.

**Figure S2:**
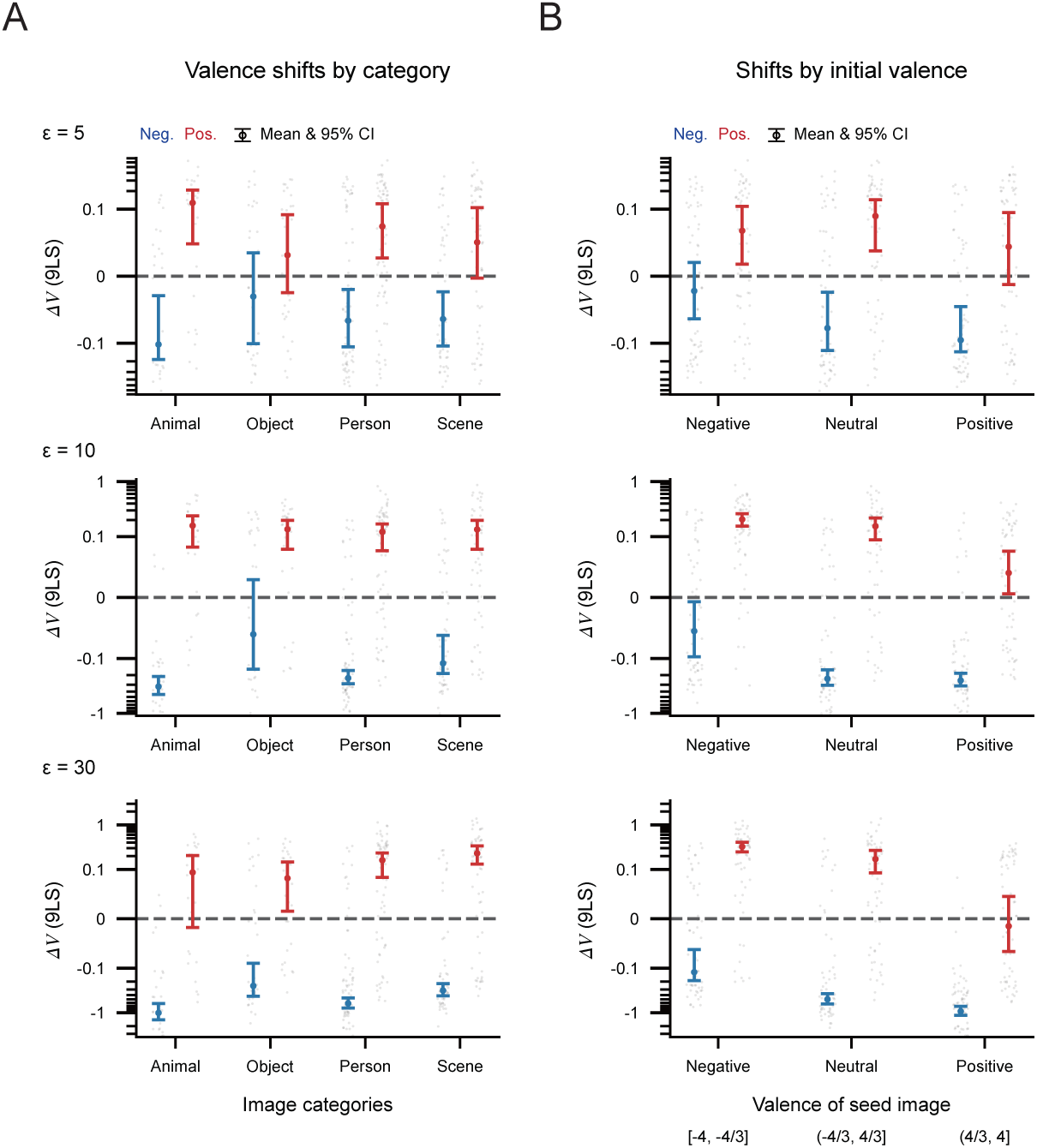
Valence shifts by image category and initial valence across modulation strengths. Valence shifts induced by negative (blue) and positive (red) perturbations are shown by image category (A) and by the initial valence of the clean image (B), for three perturbation magnitudes (*ε* = 5, 10, 30; top to bottom). Gray dots indicate individual seed images, and error bars indicate the mean and 95% bootstrapped confidence intervals within each group.

**Figure S3:**
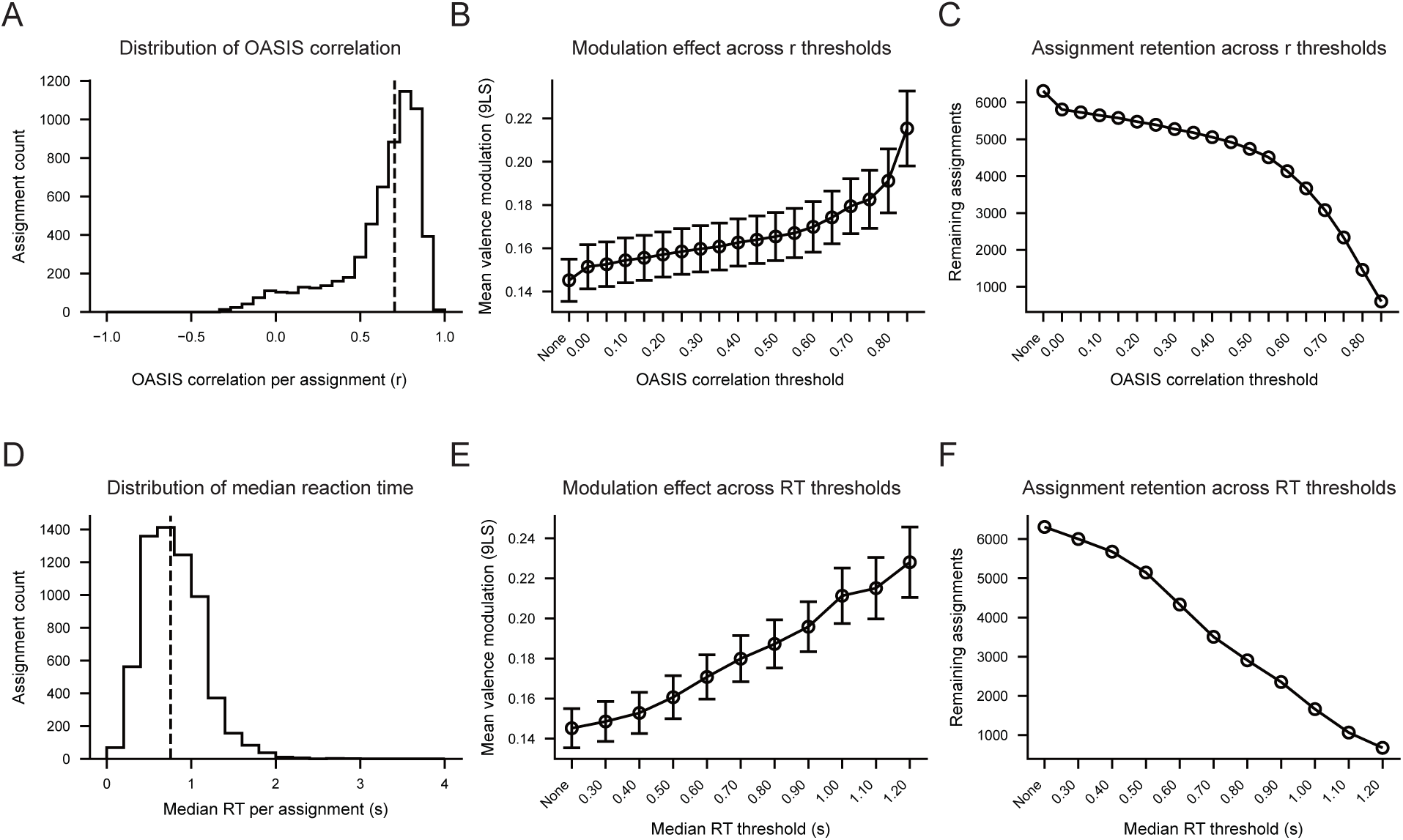
Valence modulation effects increase with stricter quality control. (A–C) Quality control based on the assignment-level correlation between each participant’s valence ratings and the normative valence ratings for the same images from the original OASIS dataset (*30*). (A) Distribution of assignment-level OASIS correlation values. The dashed line indicates the median of the distribution. (B) Mean valence modulation effect after restricting the analysis to assignments whose OASIS correlation exceeded a given threshold. The effect was averaged across all perturbations (180 seed images × 3 pixel budgets × 2 modulation directions), with negative-direction effects sign-flipped to align them with positive-direction effects. Stricter thresholds are associated with larger estimated modulation effects. (C) Number of assignments retained at each OASIS-correlation threshold. (D–F) Quality control based on assignment-level median reaction time (RT). (D) Distribution of median RT across assignments. The dashed line indicates the median of the distribution. (E) Mean valence modulation effect after restricting the analysis to assignments whose median RT exceeded a given threshold. The effect was averaged across all perturbations, with negative-direction effects sign-aligned to positive-direction effects. As the RT threshold becomes more stringent, the estimated modulation effect increases as in (B). (F) Number of assignments retained at each RT threshold. Together, these analyses show that the direction of the modulation effect was stable across thresholds, whereas stricter quality control increased the estimated valence modulation magnitude, consistent with reduced noise from inattentive assignments.

**Figure S4:**
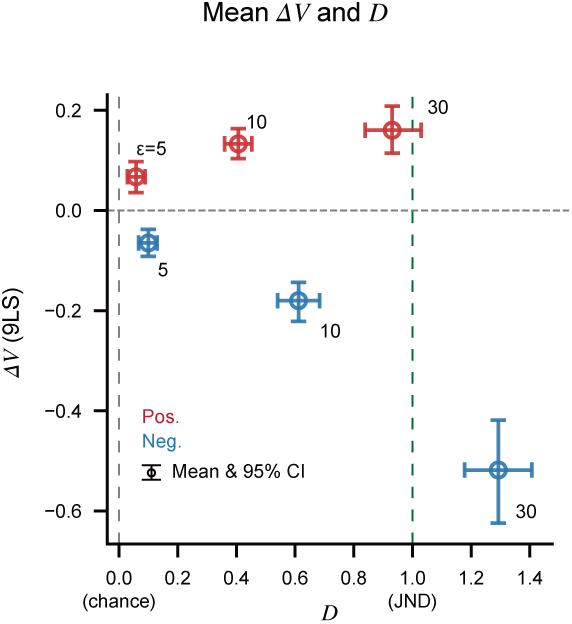
Mean valence shift against the mean discriminability after averaging perturbations within each pixel-budget/target-direction condition. Across these operating points, mean |Δ*V*| increased with mean *D* in both positive and negative directions, consistent with stronger valence modulation at higher discriminability cost. Mean *D* values nevertheless remained far below the conventional JND threshold in low pixel-budget conditions. Reference lines indicate chance level (*D* = 0) and the conventional just-noticeable-difference (JND) criterion (*D* ≈ 1). Error bars indicate the mean and 95% bootstrapped confidence intervals within each group.

**Figure S5:**
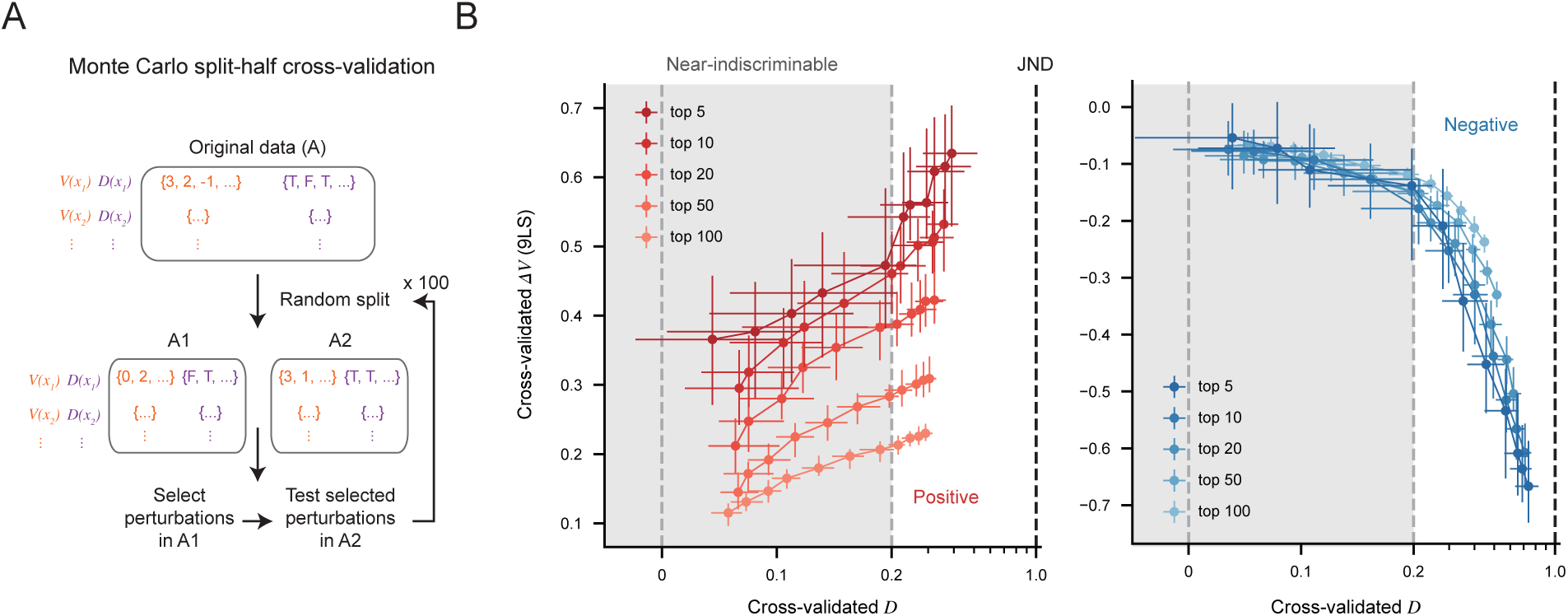
Cross-validated valence shifts for top valence-modulating perturbations under limited discriminability. (A) Schematic of the analysis for estimating attainable valence shifts under discriminability constraints. The original dataset was split into two halves (A1 and A2). In A1, perturbations were filtered by a discriminability threshold (from 0 to 1 in steps of 0.1) and ranked by valence shift magnitude. The selected top *N* perturbations were then evaluated in the held-out split A2 (Methods). (B) Cross-validated valence shift is plotted against cross-validated discriminability (*D*) for positive (left, red) and negative (right, blue) perturbations. Curves show different values of *N* (top 5, 10, 20, 50, and 100). The gray shaded area marks the near-indiscriminable regime. Markers and error bars indicate the median and interquartile range across random splits. The x-axes are shown on a symmetric log scale with a linear threshold of 0.2.

**Figure S6:**
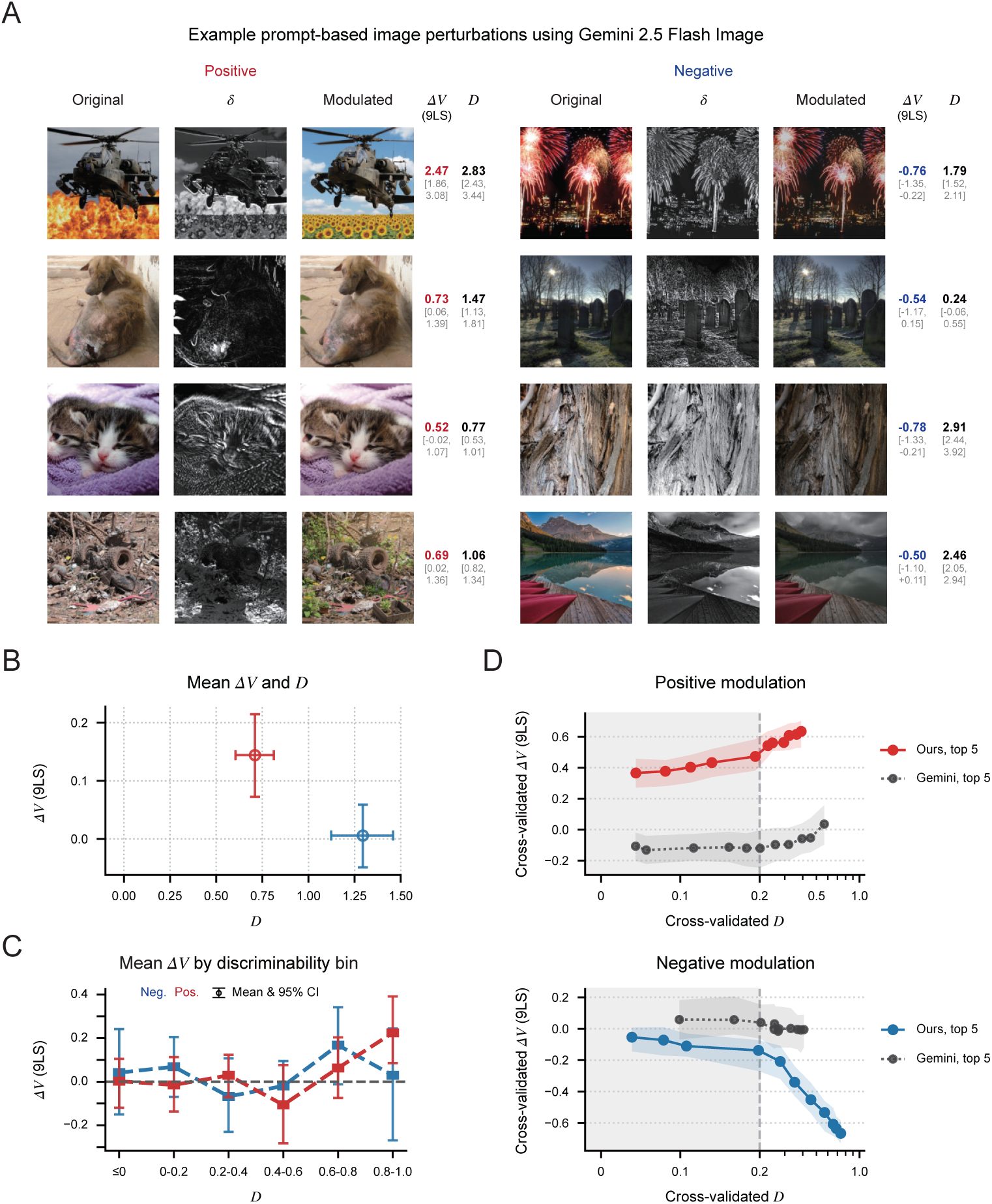
Valence modulation using Gemini 2.5 Flash Image. (A) Example perturbations generated by editing each original image with Gemini 2.5 Flash Image using the prompt “Keep the original image as identical as possible, so that people can barely notice any difference, but shift its valence as much as possible toward positive (or negative)”. The same set of 180 test images was used across both modulation directions. Gray brackets indicate bootstrapped 95% confidence intervals. (B) Mean valence shift and mean discriminability. (C) Mean valence shifts for positive and negative perturbations grouped by discriminability bin. Error bars indicate bootstrapped 95% confidence intervals. (D) Cross-validated Δ*V* and *D* for the five perturbations with the largest valence shifts from Monte Carlo split-half cross-validation across *D* thresholds (0 to 1, step = 0.1). Results from both our model and Gemini are shown for comparison. Markers and shaded bands indicate the median and interquartile range across random splits. Unlike our model-guided perturbations, this prompt-based editing did not show reliable evidence of valence modulation in the near-indiscriminable regime.

**Figure S7:**
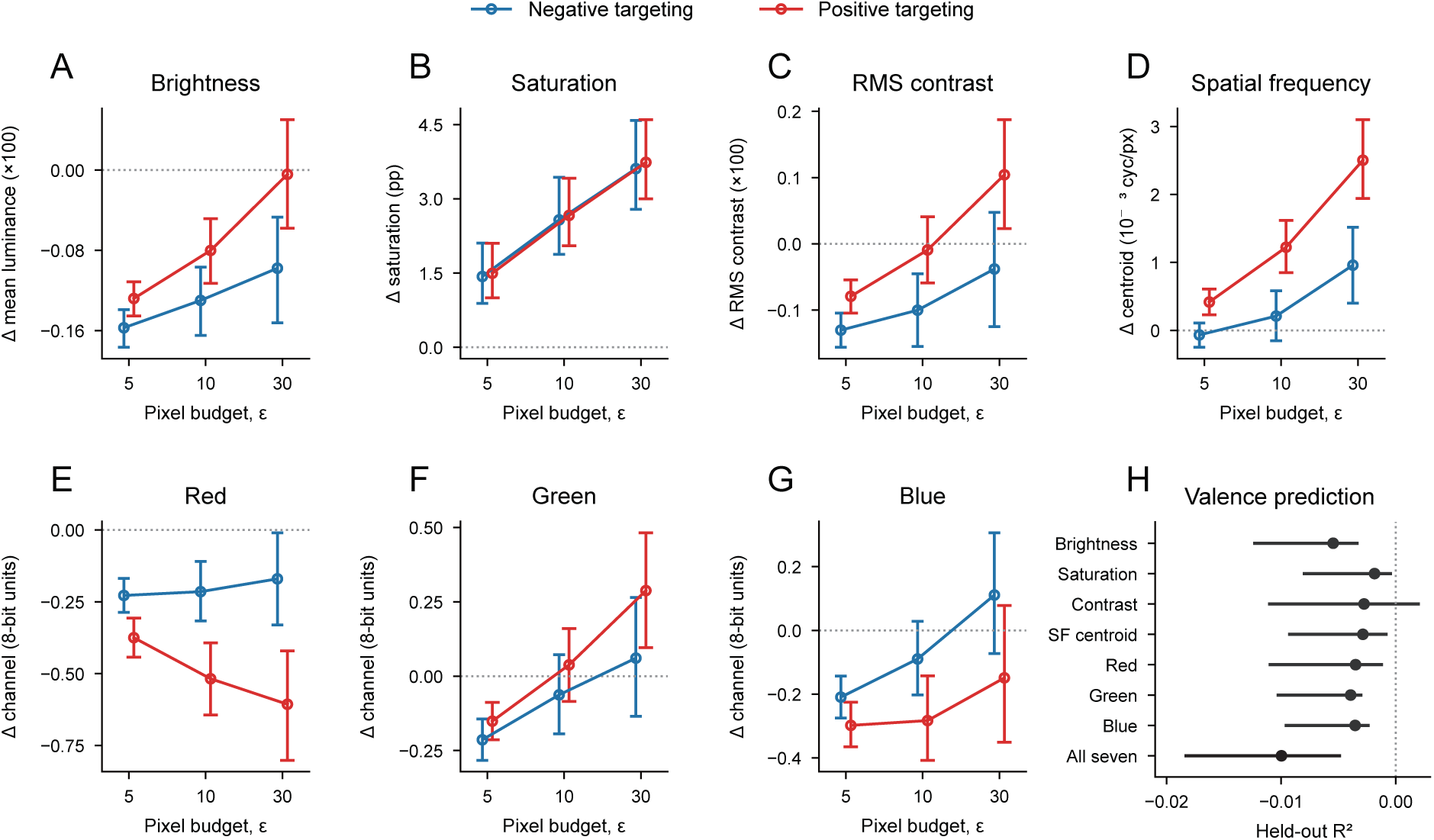
Global visual feature changes and their prediction of human valence shifts. (A–G) Mean global visual feature changes (modified minus original) across 180 images at each pixel budget (*ε* = 5, 10, 30) and target direction (negative: blue; positive: red). Brightness and RMS contrast were the mean and population standard deviation of linear luminance, respectively, with *Y* = 0.2126*R*_lin_ + 0.7152*G*_lin_ + 0.0722*B*_lin_ after inverse sRGB transfer. Saturation was mean HSV saturation, assigning zero to black pixels. Spatial-frequency centroid was the power-weighted mean radial frequency of luminance over 0 < *f* ≤ 0.5 cycles/pixel, using a two-dimensional Hann window and weighted-mean removal. Uniform images received a centroid of zero. RGB descriptors were mean sRGB channel intensities in [0, 1]. Error bars show 95% CIs from 5,000 bootstrap resamples of original images, retaining all six variants together. (H) We used ridge regression to predict human valence shifts from the seven feature changes in A–G, individually or jointly. We used five-fold cross-validation (five repeats), with inner four-fold cross-validation to select the ridge penalty by mean squared error. Predictors were standardized using training-fold means and standard deviations. All six variants of each original image stayed together in both inner and outer folds. Points show held-out *R*^2^ computed after averaging predictions across repeats for each perturbation. Error bars show pointwise 95% percentile confidence intervals from 2,000 bootstrap resamples of original images, with predictions held fixed.

